# Chemical Class Prediction from Tandem Mass Spectra through Hierarchical, Large-Scale Molecular Pretraining

**DOI:** 10.64898/2026.12.18.775389

**Authors:** Alexander Collins, Yan Zhou Chen, Frederick Zhang, Soha Hassoun

## Abstract

A central challenge in untargeted metabolomics is extracting meaningful chemical information from tandem mass spectra when the underlying molecular structures cannot be confidently identified. Predicting chemical classes provides an alternative for characterizing metabolites without requiring exact molecular identification. Large molecular structure databases offer an opportunity to improve chemical class prediction beyond what is achievable with limited spectral training data. Here, we introduce MSClassifier, which decouples spectral representation learning from class classification through an intermediate molecular fingerprint representation. This design enables a hierarchical classification head to be pretrained on over one million molecular structures independently of spectral data. MSClassifier outperforms spectral classification baselines on MassSpecGym and achieves a 47.2% relative improvement in per-class average precision over CANOPUS on molecules structurally distinct from those used in training. We show that hierarchical classification and large-scale pretraining improve performance, with the latter increasing per-class average precision for rare classes by 56.3%. Importantly, bypassing molecular identification enables MSClassifier to provide more reliable class assignments than retrieval-based approaches when the true molecule is absent from the candidate database. In a maize metabolomics case study, MSClassifier extends chemical-class annotation to 4,271 of 4,648 spectral features, of which only 72 were linked to a metabolite annotation, recovering previously reported treatment-associated patterns and highlighting additional class-level differences. These results demonstrate the value of hierarchical, large-scale molecular pretraining for accurate and comprehensive chemical class prediction, enabling meaningful interpretation of untargeted metabolomics data beyond structurally identified metabolites.

## Introduction

Tandem mass spectrometry is a primary tool for characterizing small molecules that promises to deliver key insights into the molecular composition of biological systems for a wide range of applications, including biomarker discovery, environmental chemistry, and natural product research. Despite tremendous recent advances in computational metabolomics ^1^, translating measured spectra to molecular identities remains a challenge due to the vast chemical diversity of metabolites, incomplete and limited coverage of reference libraries, and the complex, often instrument-dependent nature of fragmentation patterns.

When full structural annotation is unattainable, assigning a spectrum to a chemical class offers a valuable intermediate representation. Class-level annotation captures structural information by grouping molecules that share common chemical motifs, such as functional groups (e.g., alcohols, ketones), structural scaffolds (e.g., steroids, flavonoids), or biosynthetic origins (e.g., terpenes, alkaloids). This abstraction captures meaningful structural information while relaxing the requirement of exact identification, often revealing biologically relevant relationships that would otherwise be overlooked. The practical value of class-level annotation has been demonstrated across diverse biological applications. In plant metabolomics, classifying spectral features revealed lipid classes that were differentially abundant under multiple stress conditions, generating hypotheses about metabolic adaptation^2^. In lipidomics, subclass-level annotation linked bile acid and lipid subclasses to microbiota profiles associated with obesity^3^. Ecological metabolomics studies further showed that class-level assignments substantially expand annotation coverage when full structural identification is not feasible^4^. Class information can also enhance computational annotation workflows. For example, CONCISE, a spectral network-based method, improved the quality of annotations propagated from connected spectra by requiring class agreement^5^.

Chemical class prediction commonly relies on standardized chemical ontologies. Two widely used taxonomies are ClassyFire^6^, a hierarchical taxonomy defined by expert-curated SMARTS rules, and NPClassifier^7^, a classification framework focused on natural products. Early spectral classification methods, including Fragment Set Enrichment Analysis (FSEA), relied on curated fragment ontologies and statistical enrichment^8^. CANOPUS predicts ClassyFire classes from fingerprints predicted from spectra using CSI:FingerID^9,10^. Spec2Class predicts NPClassifier superclasses using dedicated neural networks per superclass combined with a support vector machine (SVM) integration layer^11^. While effective, these methods were developed using earlier machine learning architectures and have not been systematically benchmarked under modern spectral representation learning settings. Further, the benefits of leveraging hierarchical relationships among chemical classes and expanding molecular training data, particularly for underrepresented classes, remain insufficiently characterized.

We introduce MSClassifier, a model for predicting chemical classes directly from experimental tandem mass spectra, enabling class-level analysis without requiring full molecular identification (Figure 1a). MSClassifier decouples spectral representation learning from chemical-class prediction through an intermediate molecular fingerprint representation (Figure 1b), an approach used by recent de novo molecular structure prediction frameworks^12–14^. Specifically, MSClassifier uses a pretrained MIST model^15^, originally developed for molecular retrieval, to predict a molecular fingerprint from the input spectrum. The hierarchical classification head leverages relationships among multiple levels of the chemical class hierarchy through shared representations, building on previously developed hierarchical classification architectures^16,17^. The classification head is pretrained using a large-scale dataset comprising over one million molecular structures, expanding the chemical coverage of the classifier without requiring corresponding experimental spectra.

**Figure 1:**
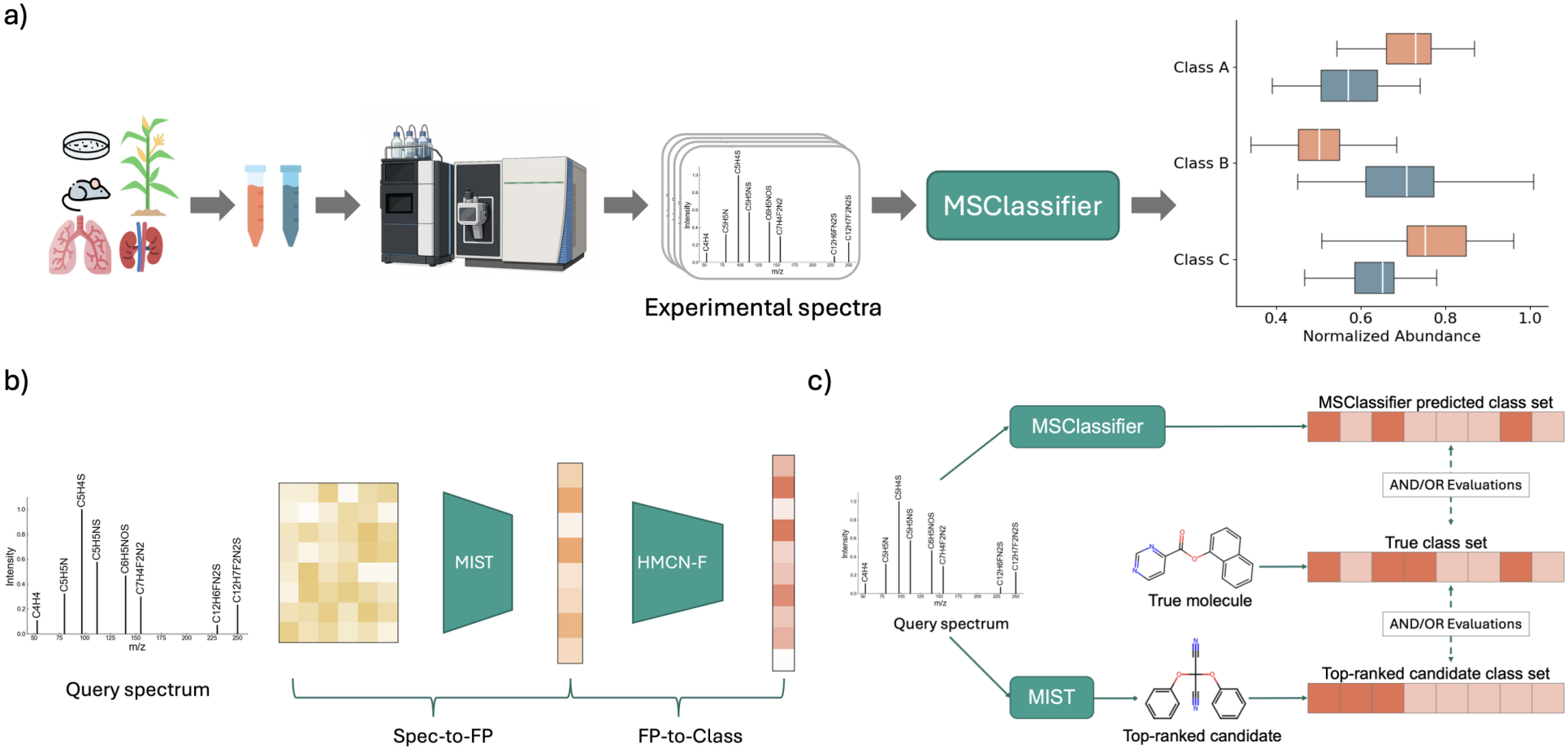
Class prediction applications and MSClassifier architecture. a) Class prediction models like MSClassifier enable comparisons of class-level molecular abundances across experimental conditions. b) MSClassifier takes a query spectrum as input and passes it through the MIST spectrum-to-fingerprint predictor, followed by the fingerprint-to-class hierarchical classification head (HMCN-F), which outputs class probabilities. c) Comparison of direct chemical class prediction by MSClassifier and retrieval-based class assignment using MIST’s top-ranked molecular candidate. The OR criterion requires at least one assigned class to be correct, whereas the AND criterion requires all assigned classes to be correct.

We evaluate MSClassifier on the MassSpecGym benchmark^18^, demonstrating improved chemical class prediction performance over baseline models using alternative spectral architectures and CANOPUS^10^, a widely used tool for spectral class prediction. Through controlled experiments, we show that hierarchical classification achieves comparable or superior performance to conventional MLP classifiers, while large-scale molecular pretraining provides substantial additional gains, particularly for rare chemical classes. We further assess the practical advantages of direct chemical class prediction over inferring classes from the top-ranked retrieved molecular structure (Figure 1c). While retrieval-based assignment performs well when the correct structure is present in the candidate database, MSClassifier provides more precise class assignments, particularly for rare classes, and more reliable assignments when the correct structure is absent.

To assess MSClassifier’s utility for biological interpretation, we apply it to an untargeted maize metabolomics study investigating the effects of seaweed extract-based biostimulants under drought stress^19^. With only 72 of 4,648 detected spectral features (1.5%) linked to a metabolite annotation, this dataset provides an opportunity to investigate chemical-class patterns beyond identified metabolites. MSClassifier extends class-level annotation across the dataset, recovering previously reported treatment-associated abundance trends and highlighting additional patterns among chemical classes not represented in the annotated metabolites. These findings demonstrate the potential of MSClassifier to support biological interpretation when molecular identification is incomplete.

## Methods

### Problem Formulation

We formulate spectra-to-class prediction as a multi-label classification task. Each spectrum

*X* is represented as a set of *n* fragment peaks,

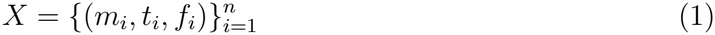

where *m*_*i*_ and *t*_*i*_ denote the mass-to-charge ratio and intensity of the *i*^th^ fragment ion, and *f*_*i*_ is the subformula annotation encoding the fragment’s elemental composition. The objective is to learn a mapping:

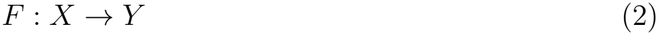

where *Y ∈ {*0, 1*}*^*C*^ is a binary vector indicating which of the *C* chemical classes are present.

### MSClassifier

MSClassifier’s architecture comprises two components (Figure S1). The spectrum-to-fingerprint encoder is based on the pretrained MIST model^15^. MIST is a set transformer that encodes MS/MS peaks as chemical formula vectors, incorporates neutral-loss relationships through a modified attention mechanism, and learns a spectrum-level representation that is used to predict molecular fingerprints. We use the MIST checkpoint provided in the FRIGID repository^12^, which was trained on the MassSpecGym training dataset to predict 4096-bit radius-2 Morgan fingerprints of the precursor molecule from its corresponding tandem mass spectrum. During MSClassifier training, the MIST encoder is kept frozen, and only the fingerprint-to-class classification head is optimized. The resulting 4096-bit fingerprint is used as the input representation to the classification head.

Because MIST requires precursor molecular formula assignments to infer fragment subformulae, we generated subformula annotations following the procedure described for MIST^15^. Briefly, we exhaustively enumerated all chemically valid subformulae of each precursor molecular formula and excluded subformulae with a Ring Double Bond Equivalent (RDBE) value below zero, indicating a chemically infeasible composition. Each remaining subformula was matched to the nearest observed peak within a 20 ppm mass tolerance. Peaks for which no valid subformula could be assigned were excluded. For spectra for which no subformula could be assigned, we instead annotated a single precursor peak with the precursor molecular formula.

The fingerprint-to-class classification head is based on the feedforward variant of the Hierarchical Multi-label Classification Network (HMCN-F) introduced by Wehrmann et al. ^16^ and subsequently adapted for enzyme promiscuity prediction by Visani et al. ^17^. The classifier leverages the hierarchical organization of the ClassyFire taxonomy by jointly predicting chemical classes at the superclass, class, and subclass levels. The architecture consists of a three-layer global trunk and three local branches, with one branch corresponding to each ClassyFire tier. The first trunk layer maps the 4096-dimensional fingerprint to a hidden representation of size 1024. Each subsequent trunk layer concatenates the hidden representation from the preceding layer with the original 4096-dimensional fingerprint and projects the resulting representation to the same 1024-dimensional hidden size. Each local branch takes the output of its corresponding trunk layer, passes it through a single hidden layer, and produces logits for the corresponding ClassyFire tier.

The three ClassyFire tiers are trained simultaneously using a binary cross-entropy (BCE) objective:

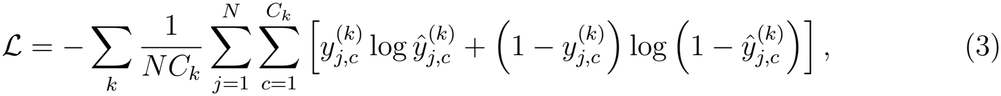

where *N* is the number of spectra, *C*_*k*_ is the number of classes at ClassyFire tier *k*, 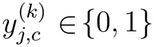 indicates whether class *c* is present at tier *k* for spectrum *j*, and 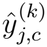 is the corresponding predicted probability. The loss is averaged over the classes within each tier and summed across the three ClassyFire tiers.

### Baselines

We introduce four baseline architectures for comparison with MSClassifier: *BinnedSpectra, MZTransformer, DreaMS*, and *SubformulaTransformer* (Figure S2). Consistent with MSClassifier, these models comprise two components: a spectral encoder followed by a nonhierarchical multilayer perceptron (MLP)-based classification head. Unlike MSClassifier, which jointly predicts all three ClassyFire tiers using a shared hierarchical classification head, each baseline uses independently trained MLP classifiers for the superclass, class, and subclass tiers. Thus, the baselines do not explicitly share information across tiers during classification. Each classifier is trained using a binary cross-entropy (BCE) objective:

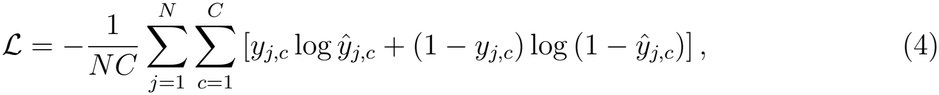

where *N* is the number of spectra, *C* is the number of classes in the predicted ClassyFire class tier, *y*_*j,c*_ *∈ {*0, 1*}* indicates whether class *c* is present for spectrum *j*, and *ŷ*_*j,c*_ is the corresponding predicted probability.

The *BinnedSpectra* model is an MLP-based model that takes a binned spectrum as input. Each spectrum is represented as a vector *b ∈ ℛ*^1000^ constructed using 1 Da *m/z* bins spanning 1–1000 Da. The *i*^*th*^ bin, *b*_*i*_, sums the intensities of peaks with *m/z* values between 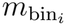 and 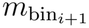, such that 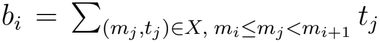. The learned spectral representation *z* is passed to the MLP-based classification head.

The *MZTransformer* model uses a set transformer architecture, while taking peak *m/z* and intensity as input features. The model produces peak embeddings along with a global spectrum embedding represented by the `[CLS]` token. This `[CLS]` token serves as the spectral representation *z*, which is passed to the MLP-based classification head.

The *DreaMS* model is a self-supervised pretrained architecture^20^. The model is pretrained on a large dataset of unlabeled spectra and has been shown to learn spectral embeddings that are organized by molecular composition without access to molecular structures during training. For class prediction, the spectral encoder is kept frozen during training while tuning the MLP-based classification head, thereby evaluating the extent to which the learned DreaMS embeddings encode class-discriminative information.

Models with access to peak subformulae may have an advantage over those using only *m/z* and intensity information. We therefore include the *SubformulaTransformer* model, a set transformer architecture that takes a set of subformula vectors as input, similar to MSClassifier. Like the *MZTransformer* model, *SubformulaTransformer* learns a global spectrum embedding through the `[CLS]` token, which is passed to the MLP-based classification head.

### Evaluation Metrics

We evaluate spectra-to-class prediction performance at the ClassyFire class tier. We primarily use average precision (AP), which summarizes the precision–recall curve and measures how effectively a model ranks true class labels above incorrect predictions. To capture complementary aspects of prediction performance, we report two forms of AP based on the axis over which predictions are aggregated: per-spectrum AP and per-class AP.

Per-spectrum AP is computed independently for each spectrum by treating its class labels as a multi-label prediction task and calculating the AP across all class labels. The resulting values are then averaged across spectra, yielding an instance-level measure of prediction performance. Since common chemical classes occur in a larger fraction of spectra, this metric reflects performance across the observed spectrum distribution and is therefore influenced more strongly by common classes. Per-class AP is instead computed independently for each chemical class across all spectra and then averaged across classes. This gives equal weight to each class and therefore provides a more balanced measure of performance across common and rare chemical classes. For *N* spectra and *C* class labels, these metrics are defined as:

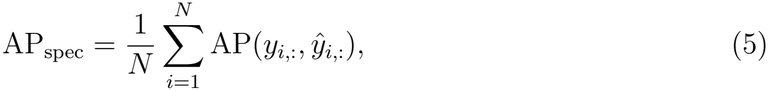

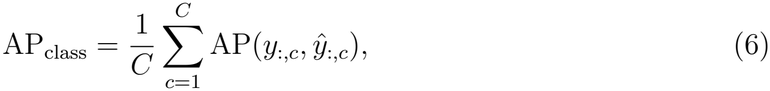

where *y*_*i*,:_ and *ŷ*_*i*,:_ denote the true and predicted class label vectors for spectrum *i*, respectively, and *y*_:,*c*_ and *ŷ*_:,*c*_ denote the true and predicted values for chemical class *c* across all spectra. We additionally report precision@*k*, which measures the proportion of correct classes among the top-*k* predictions, where *k* corresponds to the number of class labels associated with the given spectrum. For each spectrum, predicted class scores are ranked in descending order, and the top-*k* classes are selected. Precision@*k* is calculated as the fraction of these predictions that are correct, and the final metric is obtained by averaging across all spectra. For our comparisons of classification heads and training protocols, 95% confidence intervals are computed using bootstrap sampling of the test spectra (1,000 resamples). The set of evaluated classes is fixed to those present in the full test set; a class with no positive examples in a given resample contributes an AP of 0 to AP_class_ for that resample.

### Training

The hierarchical classification head of MSClassifier is trained on a large-scale structural database, the CANOPUS-Mol dataset. Fingerprints are computed using Morgan fingerprints. The model is trained with the Adam optimizer at a learning rate of 1 *×* 10^−3^ and a batch size of 256, chosen for computational efficiency given the size of the pretraining dataset, for up to 200 epochs with early stopping (patience = 10 epochs).

Baseline models are similarly trained, using the same training and validation splits, and each is hyperparameter-tuned. Optimization used the Adam optimizer with learning rate 1 *×* 10^−4^ and batch size 64. Models were trained for up to 200 epochs with early stopping based on validation loss for MLP heads and validation per-spectrum AP for hierarchical heads (patience = 10 epochs). The *BinnedSpectra, MZTransformer*, and *SubformulaTransformer* models are trained end-to-end with the classification head. For the pretrained *DreaMS* models, the DreaMS encoder is kept frozen, and only the classification head is optimized. All experiments were implemented in PyTorch and trained on NVIDIA A100 GPUs.

### Class Assignment from Top-Ranked Retrieved Molecular Candidates

An alternative to direct class prediction is molecular retrieval, in which the class of the top-ranked candidate is used as the predicted class assignment. We compare against this approach using MIST, which predicts a molecular fingerprint from a query spectrum and ranks candidate structures by Tanimoto similarity to their fingerprints. This approach requires a predefined candidate set. Because the ClassyFire server was not consistently available during this study, we used MSClassifier’s pretrained fingerprint-to-class classification head as a surrogate for ClassyFire, assigning chemical classes directly from the 4096-bit Morgan fingerprint of each candidate structure. Using the same classification head for both approaches controls for differences in the fingerprint-to-class mapping, allowing a more direct comparison of spectral class prediction and retrieval-based class assignment.

For each query spectrum *X*_*q*_, we compare the class sets predicted by MSClassifier and MIST against the ground-truth ClassyFire classes *Y*_*q*_ of the corresponding molecule. Predicted class sets are obtained by thresholding class probabilities using method-specific thresholds *τ*_MSClassifier_ and *τ*_MIST_, respectively. For MSClassifier, the predicted class set *Ĉ*_*q*_ is obtained by thresholding its spectrum-derived class-probability vector *Ŷ*_*q*_ *∈* [0, 1]^*C*^:

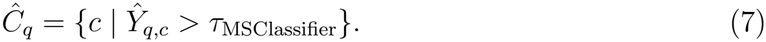

For MIST, the top-ranked candidate’s 4096-bit Morgan fingerprint is passed to the classification head to obtain a structure-derived class-probability vector 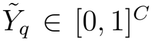, which is similarly thresholded to produce the predicted class set 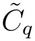 :

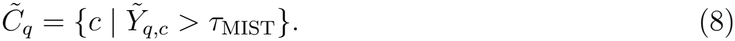

Because spectrum-predicted and computed molecular fingerprints may yield different class-probability distributions, the two thresholds are optimized independently to maximize exact match accuracy on the benchmark validation set, sweeping values from 0 to 0.999 in increments of 0.001.

We evaluate both methods in two settings: (i) all queries and (ii) queries for which the true molecule is excluded from the candidate set, simulating retrieval when the query compound is absent from the reference database. For either predicted set 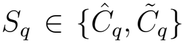, we define AND-correct predictions as non-empty sets containing only classes of the true molecule, and OR-correct predictions as sets containing at least one correct class:

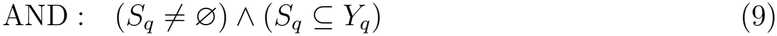

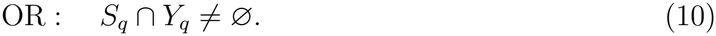

We report the percentage of queries satisfying each criterion, along with the mean per-query precision and recall:

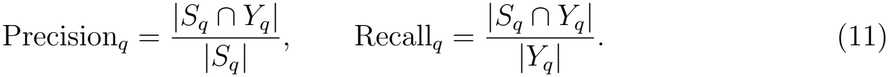

To further assess class-specific reliability and coverage, we calculate per-class precision and recall:

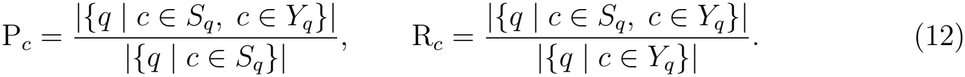

Per-class precision is evaluated for classes predicted at least once by both methods, whereas recall is evaluated across all classes represented among the true molecules.

## Results

### Dataset

To train and evaluate MSClassifier, we used the MassSpecGym benchmark dataset,^18^ developed for benchmarking three mass spectrometry-related tasks, including molecular candidate ranking, molecular generation, and spectra simulation. The dataset comprises 231,104 tandem mass spectra from 31,602 unique molecules. Molecules were partitioned into training, validation, and test sets using the Maximum Common Edge Subgraph (MCES) molecular similarity metric, with a minimum MCES distance of 10 between molecules in different splits to evaluate generalization to structurally dissimilar molecules (Table 1). For a leakage-controlled comparison with CANOPUS, we further restricted the MassSpecGym test set by excluding molecules with an MCES distance below 10 from any molecule used to train CANOPUS. We refer to the resulting subset as MassSpecGym-CANOPUS.

**Table 1:**
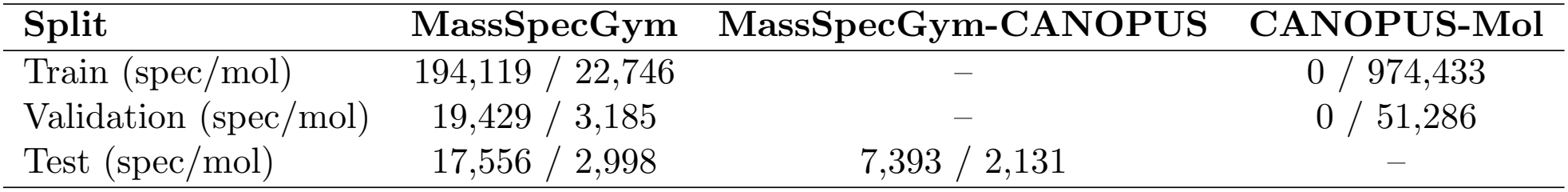
Dataset splits of MassSpecGym, MassSpecGym-CANOPUS subset, and CANOPUS-Mol with corresponding numbers of spectra and molecules.

| **Split** | **MassSpecGym** | **MassSpecGym-CANOPUS** | **CANOPUS-Mol** |
|---|---|---|---|
| Train (spec/mol) | 194,119 / 22,746 | – | 0 / 974,433 |
| Validation (spec/mol) | 19,429 / 3,185 | – | 0 / 51,286 |
| Test (spec/mol) | 17,556 / 2,998 | 7,393 / 2,131 | – |

To train the fingerprint-to-class classification head, we used the CANOPUS-Mol dataset, a publicly available set of PubChem structures with ClassyFire chemical-class annotations released with CANOPUS^10^, from which we obtained 1,026,857 molecular structures (Section S2.1). Unlike spectral datasets, CANOPUS-Mol does not require paired MS/MS spectra, enabling large-scale pretraining of the classification head independently of the spectral encoder. To prevent overlap with the MassSpecGym test set, we excluded 1,138 compounds also present in the benchmark. From the remaining compounds, we held out 51,286 (5%) for validation, leaving 974,433 molecules for training. Empirically, fine-tuning the classification head on the benchmark training dataset yielded no consistent improvements across evaluation metrics. We therefore selected the classification head pretrained on CANOPUS-Mol without further fine-tuning (Section S2.2).

### Improved Molecular Class Prediction with MSClassifier

MSClassifier consistently outperforms the baseline models on the full MassSpecGym test set and outperforms CANOPUS on the MassSpecGym-CANOPUS subset across all evaluated metrics (Table 2). On the full MassSpecGym test set, MSClassifier achieves an AP_spec_ of 0.859, an AP_class_ of 0.468, and a Precision@*k* of 0.813. These correspond to relative improvements of 5.3%, 155.7%, and 12.4%, respectively, over the strongest baseline, *SubformulaTransformer*, which achieves 0.816, 0.183, and 0.723 on the corresponding metrics. Notably, *SubformulaTransformer* substantially outperforms *MZTransformer*, highlighting the value of peak subformula information over conventional *m/z*-based spectral representations. MSClassifier further improves upon *SubformulaTransformer*, demonstrating that substantial gains can be achieved beyond the use of subformula information alone.

**Table 2:** Class prediction performance on (a) the full MassSpecGym test set and (b) the MassSpecGym-CANOPUS subset. Values are point estimates on the full test set with 95% percentile bootstrap confidence intervals (1,000 resamples) in parentheses.

| Method | AP<sub>spec</sub> | AP<sub>class</sub> | Precision@k |
|---|---|---|---|
| **(a) MassSpecGym** |  |  |  |
| BinnedSpectra | 0.641 (0.639–0.643) | 0.051 (0.049–0.055) | 0.564 (0.562–0.566) |
| MZTransformer | 0.660 (0.658–0.662) | 0.062 (0.061–0.065) | 0.581 (0.579–0.583) |
| DreaMS | 0.716 (0.713–0.718) | 0.100 (0.098–0.106) | 0.634 (0.631–0.636) |
| SubformulaTransformer | 0.816 (0.814–0.818) | 0.183 (0.178–0.191) | 0.723 (0.721–0.725) |
| MSClassifier | **0.859** (0.856–0.861) | **0.468** (0.455–0.481) | **0.813** (0.811–0.816) |
| **(b) MassSpecGym-CANOPUS** |  |  |  |
| CANOPUS | 0.819 (0.816–0.822) | 0.309 (0.299–0.325) | 0.740 (0.736–0.743) |
| MSClassifier | **0.843** (0.840–0.846) | **0.455** (0.436–0.470) | **0.790** (0.787–0.793) |

On the MassSpecGym-CANOPUS subset, MSClassifier likewise outperforms CANOPUS across all three metrics, achieving an AP_spec_ of 0.843, an AP_class_ of 0.455, and a Precision@*k* of 0.790, compared with 0.819, 0.309, and 0.740 for CANOPUS, respectively. These results correspond to relative improvements of 2.9%, 47.2%, and 6.8%, respectively. Although their spectral encoders, molecular fingerprints, and training procedures differ, both MSClassifier and CANOPUS employ a two-stage approach that leverages large-scale molecular training data for fingerprint-to-class prediction, making CANOPUS a particularly relevant comparator.

Across both benchmark comparisons, MSClassifier achieves substantially larger relative improvements in AP_class_ than in AP_spec_, demonstrating the particular strength of MSClassifier when chemical classes are weighted equally, irrespective of their frequency in the test set. To better understand the sources of these performance gains, we next investigate the contributions of hierarchical classification and large-scale molecular pretraining.

### Impact of Hierarchical Classification Across Spectral Encoders

A distinguishing feature of MSClassifier is its hierarchical classification head, which leverages information across multiple levels of the ClassyFire hierarchy. Importantly, this architecture is not restricted to molecular fingerprint representations and can be readily applied to other learned spectral representations. To investigate whether the benefits of hierarchical classification extend beyond fingerprint-based representations, we compare MLP- and hierarchical classification-based heads across three spectral encoders (Table 3). With the *DreaMS* encoder, hierarchical classification improves AP_spec_ from 0.716 to 0.722, AP_class_ from 0.100 to 0.114, and Precision@*k* from 0.634 to 0.642. With the *SubformulaTransformer* encoder, the two classification heads achieve comparable performance. The benefits of hierarchical classification are most pronounced with the *MIST* encoder, where AP_class_ increases from 0.369 to 0.468 (26.8% relative improvement), while AP_spec_ and Precision@*k* improve from 0.842 to 0.859 and from 0.789 to 0.813, respectively.

**Table 3:** Class prediction performance on MassSpecGym across various spectral encoders with an MLP-based versus a hierarchical classification-based classification head. Values are point estimates on the full test set with 95% percentile bootstrap confidence intervals (1,000 resamples) in parentheses. The best metric value within each encoder section is **bolded**.

| Method | AP<sub>spec</sub> | AP<sub>class</sub> | Precision@k |
|---|---|---|---|
| *DreaMS encoder* |  |  |  |
| MLP head | 0.716 (0.713–0.718) | 0.100 (0.098–0.106) | 0.634 (0.631–0.636) |
| Hierarchical-based head | **0.722** (0.720–0.724) | **0.114** (0.112–0.121) | **0.642** (0.640–0.645) |
| *SubformulaTransformer encoder* |  |  |  |
| MLP head | **0.816** (0.814–0.818) | 0.183 (0.178–0.191) | **0.723** (0.721–0.725) |
| Hierarchical-based head | 0.812 (0.810–0.814) | **0.187** (0.180–0.194) | 0.719 (0.717–0.721) |
| *MIST encoder* |  |  |  |
| MLP head | 0.842 (0.840–0.845) | 0.369 (0.359–0.382) | 0.789 (0.786–0.791) |
| Hierarchical-based head | **0.859** (0.856–0.861) | **0.468** (0.455–0.481) | **0.813** (0.811–0.816) |

Given the strong performance of hierarchical classification with the MIST encoder, we further compare three approaches to leveraging the ClassyFire hierarchy. The hierarchical classification head (HMCN-F) used in MSClassifier shares learned representations across hierarchical levels through a global trunk with tier-specific classification branches. In contrast, C-HMCNN explicitly enforces consistency between parent and child class predictions, while a graph attention network (GAT) models the hierarchy as a graph and propagates information across chemical classes. HMCN-F achieves the highest point estimates across all three metrics, although the confidence intervals for AP_class_ overlap with those of C-HMCNN. Additional architectural details and results are provided in Section S2.3. These results highlight the importance of how hierarchical information is incorporated into the classification architecture: sharing representations across classification tiers is more effective than explicitly enforcing hierarchical consistency or propagating information through graph attention. Moreover, hierarchical classification benefits extend beyond fingerprint-based representations, with the largest relative gains observed in per-class prediction performance.

### Expanded Molecular Training Improves Rare-Class Predictions

MSClassifier decouples spectral representation learning from class classification by predicting molecular fingerprints as an intermediate representation, enabling large-scale pretraining of the hierarchical classification head using molecular data alone. Compared with MassSpecGym, the CANOPUS-Mol dataset provides substantially greater molecular coverage across classes, with particularly pronounced increases in representation for rare classes (Section S2.4). To assess the impact of this expanded coverage, we stratified test-set classes into rare, middle-frequency, and common groups, each accounting for approximately one-third of test-set label occurrences (Section S2.5).

Pretraining the classification head on CANOPUS-Mol substantially improves AP_class_ across rare and middle-frequency classes compared with training exclusively on MassSpecGym (Table 4). The greatest benefit is observed for rare classes, where AP_class_ increases from 0.284 to 0.444, an absolute improvement of 0.160. Middle-frequency classes also improve, from 0.818 to 0.847, whereas common classes show only a marginal increase, from 0.983 to 0.987. These gains raise the overall AP_class_ from 0.316 to 0.468, highlighting the value of large-scale molecular pretraining, particularly for classes underrepresented in the spectral training data.

**Table 4:** Performance of MSClassifier with the classification head trained on MassSpecGym or CANOPUS-Mol, and class prediction using ground-truth molecular fingerprints as input to the classification head trained on CANOPUS-Mol. Performance of AP_class_ is broken down by class frequency (Rare, Mid, and Common). Values are point estimates on the full test set with 95% percentile bootstrap confidence intervals (1,000 resamples) in parentheses.

|  | **MSClassifier** |  | **Class prediction from ground-truth FP** |
| Metric | MassSpecGym | CANOPUS-Mol | CANOPUS-Mol |
|---|---|---|---|
| AP<sub>class</sub> |  |  |  |
| Rare | 0.284 (0.280–0.296) | **0.444** (0.430–0.458) | 0.799 (0.776–0.804) |
| Mid | 0.818 (0.815–0.822) | **0.847** (0.844–0.851) | 0.975 (0.974–0.976) |
| Common | 0.983 (0.981–0.984) | **0.987** (0.986–0.988) | 0.999 (0.999–0.999) |
| Overall | 0.316 (0.312–0.328) | **0.468** (0.455–0.481) | 0.809 (0.787–0.814) |
| AP<sub>spec</sub> (Overall) | 0.845 (0.843–0.847) | **0.859** (0.856–0.861) | 0.974 (0.974–0.975) |

**Table 5:** Comparison of direct chemical-class prediction using MSClassifier and class assignment from the top-ranked MIST candidate at (a) the query level and (b) the class level, with evaluations performed against ground-truth ClassyFire classes using the original candidate sets and after removal of the true molecule. Bold values indicate the better-performing method within each comparison.

| **(a) Query-level evaluation** |  |  |  |  |  |
|  |  | Original candidate set |  | True molecule removed |  |
| Metric |  | MSClassifier | MIST | MSClassifier | MIST |
|---|---|---|---|---|---|
| AND correctness (%) |  | 39.2 | **45.5** | **39.2** | 33.8 |
| Precision |  | **0.858** | 0.851 | **0.858** | 0.815 |
| Recall |  | 0.790 | **0.829** | 0.790 | **0.791** |
| **(b) Class-level evaluation** |  |  |  |  |  |
|  |  | Original candidate set |  | True molecule removed |  |
| Metric | Class frequency | MSClassifier | MIST | MSClassifier | MIST |
| Precision | Rare | **0.677** | 0.604 | **0.682** | 0.489 |
|  | Mid | 0.792 | **0.825** | **0.792** | 0.784 |
|  | Common | 0.969 | **0.971** | **0.969** | 0.964 |
|  | Overall | **0.688** | 0.621 | **0.692** | 0.512 |
| Recall | Rare | 0.365 | **0.474** | **0.365** | 0.362 |
|  | Mid | 0.766 | **0.792** | **0.766** | 0.746 |
|  | Common | 0.948 | **0.971** | 0.948 | **0.964** |
|  | Overall | 0.390 | **0.494** | **0.390** | 0.386 |

To assess the extent to which fingerprint prediction errors limit downstream classification, we evaluated the pretrained classification head using ground-truth molecular fingerprints instead of spectrum-predicted fingerprints (Table 4). The predictions based on the ground-truth molecular fingerprints achieve an AP_class_ of 0.809 and an AP_spec_ of 0.974. The improvement in AP_class_ is greatest for rare classes (0.799 vs. 0.444), followed by middle-frequency classes (0.975 vs. 0.847) and common classes (0.999 vs. 0.987). Although expanded molecular training substantially improves rare-class prediction, the substantial performance gap between classification using ground-truth and spectrum-predicted fingerprints indicates that fingerprint prediction from MS/MS spectra remains a major source of classification error, particularly for rare classes.

### MSClassifier Provides More Precise Class Assignments than Top-Ranked Retrieved Candidates

We compared chemical class assignment by MSClassifier and a retrieval-based approach using MIST on the MassSpecGym test set with *τ*_MSClassifier_ = 0.497 and *τ*_MIST_ = 0.513. At the query level, the relative performance of the two approaches depends on whether the true molecule is present in the candidate set. With the original candidate sets, MIST produced more AND-correct class sets (nonempty and containing no incorrect assignments) than MSClassifier (45.5% vs. 39.2%), reflecting the 41.6% of queries for which MIST ranks the true molecule first and the assigned classes are predicted from the true structure. When the true molecule was removed from the candidate set, MSClassifier produced more AND-correct class sets (39.2% vs. 33.8%). Both approaches were OR-correct for all queries, indicating that recovering at least one correct chemical class is insufficient to distinguish their performance. With the original candidate sets, MSClassifier achieves slightly higher mean per-query precision (0.858 vs. 0.851), whereas the retrieval-based approach achieves higher recall (0.829 vs. 0.790). When the true molecule is removed, MSClassifier achieves higher precision (0.858 vs. 0.815) with comparable recall (0.790 vs. 0.791).

At the class level, MSClassifier assigns classes more precisely, whereas the retrieval-based approach recovers more of the true classes. Across classes assigned by both methods, MSClassifier achieves a higher mean per-class precision than the top-ranked candidate (0.688 vs. 0.621). In contrast, mean per-class recall, evaluated across all ground-truth classes, is higher for the retrieval-based approach (0.494 vs. 0.390). Both differences are concentrated in rare classes, for which MSClassifier achieves a mean precision of 0.677 compared with 0.604, while the retrieval-based approach achieves a mean recall of 0.474 compared with 0.365. MSClassifier achieves higher precision for 120 rare classes compared with 68 for the top-ranked candidate (28 ties), whereas the retrieval-based approach achieves higher recall for 167 rare classes compared with 25 (65 ties; Section S2.6).

The advantage of retrieval-based assignment diminished when the true structure was absent from the candidate pool. Removing the true molecule from the candidate set reduces the overall mean per-class precision of the retrieval-based approach from 0.621 to 0.512 and its mean per-class recall from 0.494 to 0.386. The degradation is particularly pronounced for rare classes, for which precision decreases from 0.604 to 0.489 and recall from 0.474 to 0.362, leaving MSClassifier more precise for 141 rare classes compared with 39 (31 ties). In contrast, MSClassifier’s predictions were independent of the candidate set and therefore remain unchanged. Minor variations in MSClassifier’s reported mean per-class precision arise from differences in the set of classes assigned by both methods across the two evaluation settings.

Without prior knowledge of whether the true structure is present in the candidate pool, and given that retrieval accuracy on benchmark datasets may not reflect performance in real-world applications, the reliability of retrieval-based class assignment is difficult to establish. Direct chemical-class prediction does not require molecular retrieval and is therefore independent of candidate database coverage and retrieval accuracy. Moreover, it achieves higher mean per-class precision, particularly for rare classes, under both experimental settings.

### MSClassifier Extends Class-Level Interpretation of a Maize Metabolic Profile

A dataset from an untargeted metabolomics study of maize with limited structural annotation provided an opportunity to assess whether class-level prediction could extend biological interpretation beyond individually annotated metabolites. Tinte et al. ^19^ investigated the effects of seaweed extract-based biostimulants on maize plants under drought stress. Tinte et al. annotated 77 positive-mode metabolites, 68 through GNPS spectral library matching^21^ and 9 manually, which we matched to 72 of the 4,648 detected spectral features (1.5%). Thus the biological interpretation of the dataset was based on a relatively small subset of the measured metabolome. Additional details of data curation are provided in section S2.7. Class-level prediction offers a means of extending this interpretation to the substantially larger set of features lacking individual metabolite annotations.

Evaluation against the available annotations provided evidence that MSClassifier predictions captured meaningful chemical-class information in this dataset. After mapping the annotated compounds to ClassyFire classes, 67 annotations, corresponding to 64 spectral features, could be assigned class labels. MSClassifier achieved an AP_spec_ of 0.860 and an AP_class_ of 0.782 across 43 classes with at least one positive example. Among the 15 classes represented by at least 10 positive examples, the mean AP_class_ increased to 0.931, with all 15 classes achieving an AP above 0.700 (Table S4).

Class-level annotation substantially expanded the portion of the dataset available for downstream biological comparison. Molecular formula prediction and class annotation provided class-level information for 4,271 spectra (Section S2.8). The resulting class distribution included organooxygen compounds, organic oxides, and carboxylic acids and derivatives among the most frequently predicted classes across features, consistent with their prevalence among the author-annotated features.

The expanded class-level annotations also captured treatment-associated patterns reported by Tinte et al. For each predicted chemical class, the mean intensity of its predicted features was computed in each LC-MS injection and averaged over the technical replicates and harvest days of each biological replicate (pot), and treatment groups (five biological replicates each) were compared with two-sided Mann-Whitney U tests. Log_2_ fold-changes relative to control-drought plants were computed after normalizing each class’s mean intensity by the mean intensity of all analyzed features in the same injection. Consistent with the original study, which reported increased abundance of most molecular families under biostimulant treatment, carboxylic acids and derivatives and fatty acyl features showed significantly elevated predicted abundance under both soil and foliar biostimulant application under drought conditions (*p <* 0.01), with greater increases under foliar application for fatty acyls (*p <* 0.01) and carboxylic acids and derivatives (*p* = 0.032) (Figure 2a, b and Table S5). The broader class-level analysis further highlighted treatment-associated patterns, including for classes that were not represented among the limited set of individually annotated features. Prenol lipids and glycerophospholipids, two lipid classes, were absent from the 64 annotated features. Predicted prenol lipid abundance increased under both biostimulant applications, with foliar application exceeding soil application (*p <* 0.01 for all three comparisons; Figure 2c). Glycerophospholipids showed no drought effect in untreated plants but increased under both biostimulant applications (*p <* 0.01), again most strongly under foliar application (foliar vs. soil, *p <* 0.01; Figure 2d). Under foliar application, glycerophospholipids showed the largest increase in Table S5 (normalized log_2_ fold-change of 0.41 relative to control-drought plants, against a median of 0.00 across the 25 most frequent predicted classes), indicating a class-specific response beyond the general increase in metabolite abundance; the foliar increase in prenol lipids also remained significant after this normalization (*p <* 0.01). These patterns are biologically plausible: seaweed extracts contain carotenoids^22^, and Ecklonia maxima extract, the seaweed source of the biostimulant used here, reduced membrane damage in stressed maize^23^, consistent with preserved membrane phospholipids. These predictions identify prenol lipids and glycerophospholipids as candidate treatment responses not captured by the original annotation and warrant targeted validation.

**Figure 2:**
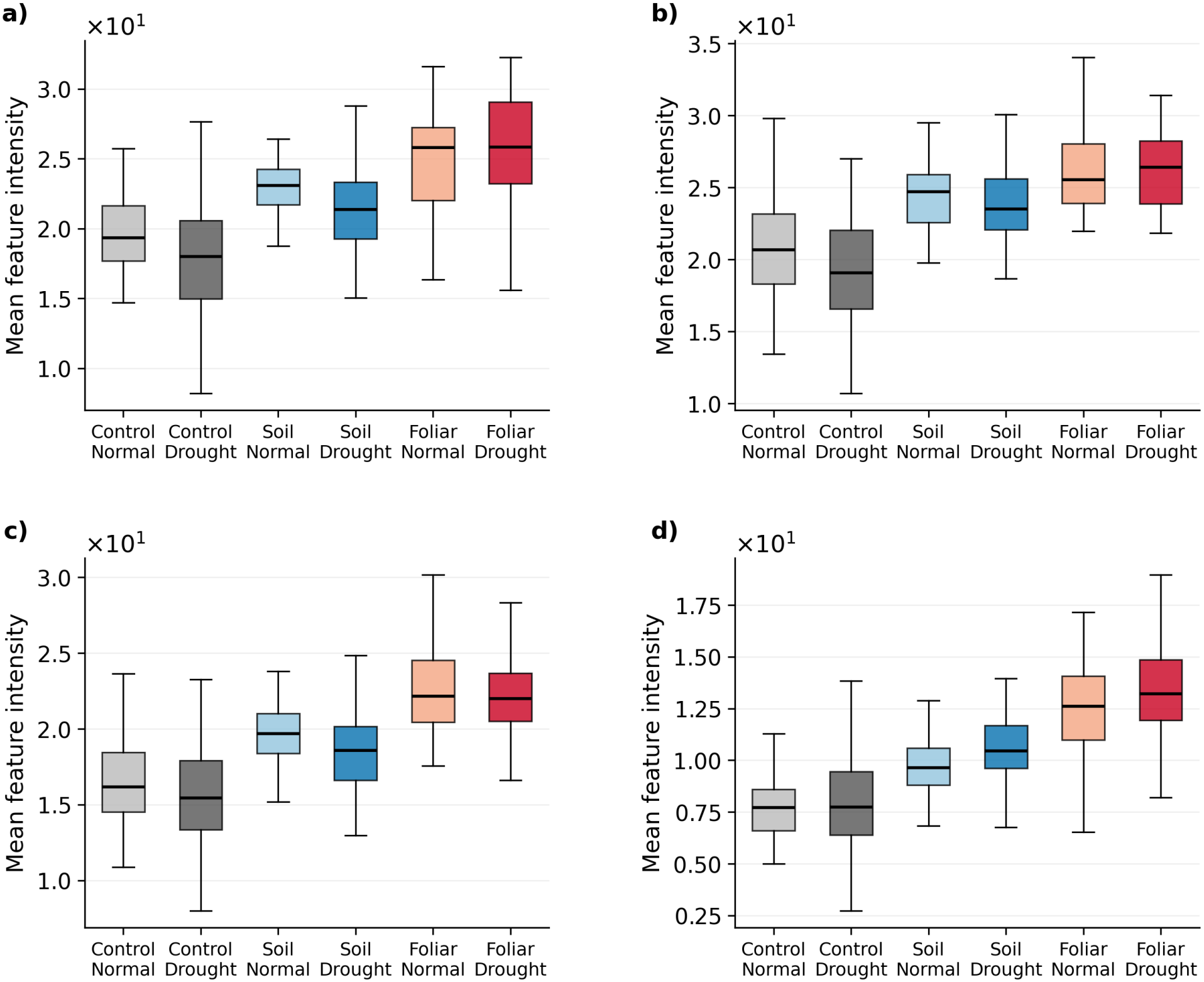
Distribution of mean feature intensity across samples by treatment group for four predicted chemical classes: a) Fatty acyls (756 features), b) Carboxylic acids and derivatives (2,336 features), c) Prenol lipids (285 features), and d) Glycerophospholipids (25 features). Each value is the mean intensity of the class’s predicted features in one LC-MS injection, and each box summarizes all injections of a treatment group: five biological replicates (pots) *×* four harvest days *×* three technical replicates. Group sample counts: Control Normal n=60, Control Drought n=60, Soil Normal n=57 (one harvest day missing), Soil Drought n=60, Foliar Normal n=60, Foliar Drought n=60.

Overall, this case study illustrates how class-level prediction can extend interpretation of an untargeted metabolomics dataset beyond the small fraction of features with individual metabolite annotations. MSClassifier recovered class-level patterns corresponding to previously reported treatment effects and highlighted additional class-level differences that may warrant further investigation. Importantly, the extended observations are based solely on computational predictions and abundance comparisons and were not experimentally verified.

## Conclusion

We presented MSClassifier, a two-stage approach to spectral chemical class prediction that decouples spectral representation learning from class classification through an intermediate molecular fingerprint representation. By combining a pretrained MIST encoder with a hierarchical classification head pretrained on a dataset of over one million molecular structures, MSClassifier achieves state-of-the-art performance on the MassSpecGym benchmark, including a 47.2% relative improvement in per-class average precision over CANOPUS on a structurally restricted evaluation subset. Our controlled experiments demonstrate the benefits of leveraging hierarchical relationships among chemical classes and expanding molecular training data independently of spectral data. Large-scale molecular pretraining is particularly beneficial for rare chemical classes, yielding a 56.3% relative improvement in per-class average precision.

Our results further highlight the practical advantages of direct chemical class prediction over class assignment through molecular retrieval. MSClassifier achieves higher mean per-class precision, particularly for rare classes, regardless of whether the true molecule is present in the candidate database. This advantage is especially pronounced when the true molecule is absent, highlighting the value of class prediction independent of candidate database coverage and retrieval accuracy. In the maize metabolomics case study, MSClassifier extended chemical class annotation to 4,271 spectral features in a dataset with only 72 individually annotated features. The resulting class-level analysis recovered previously reported treatment-associated patterns and revealed additional class-level differences that warrant experimental investigation.

Experiments using ground-truth molecular fingerprints identify spectrum-to-fingerprint prediction as a major performance bottleneck, particularly for rare chemical classes. These findings motivate continued development of spectral encoders and expansion of public spectral libraries to better represent chemical diversity. Experimental validation of predicted class-level patterns will further establish the utility of this approach for biological discovery. More broadly, our results demonstrate that accurate chemical class prediction provides a practical means of extracting chemically and biologically informative patterns from untargeted metabolomics datasets without requiring complete molecular identification.

## Data Availability

All scripts required to reproduce the reported results and run the model are publicly available at https://github.com/HassounLab/MSClassifier. The MassSpecGym dataset is provided by the authors of the publication^18^. LC-MS data used in the case study can be accessed through the original publication^19^.

## Supporting Information

The Supporting Information contains the MSClassifier and baseline architectures, pretraining and fine-tuning results, the comparison of hierarchical classification heads, the construction of the CANOPUS-Mol dataset, the class distributions of MassSpecGym and CANOPUS-Mol, the class-frequency bins and the classes assigned to each bin, per-class class-assignment comparisons, and details of the maize case study.

## For Table of Contents Only

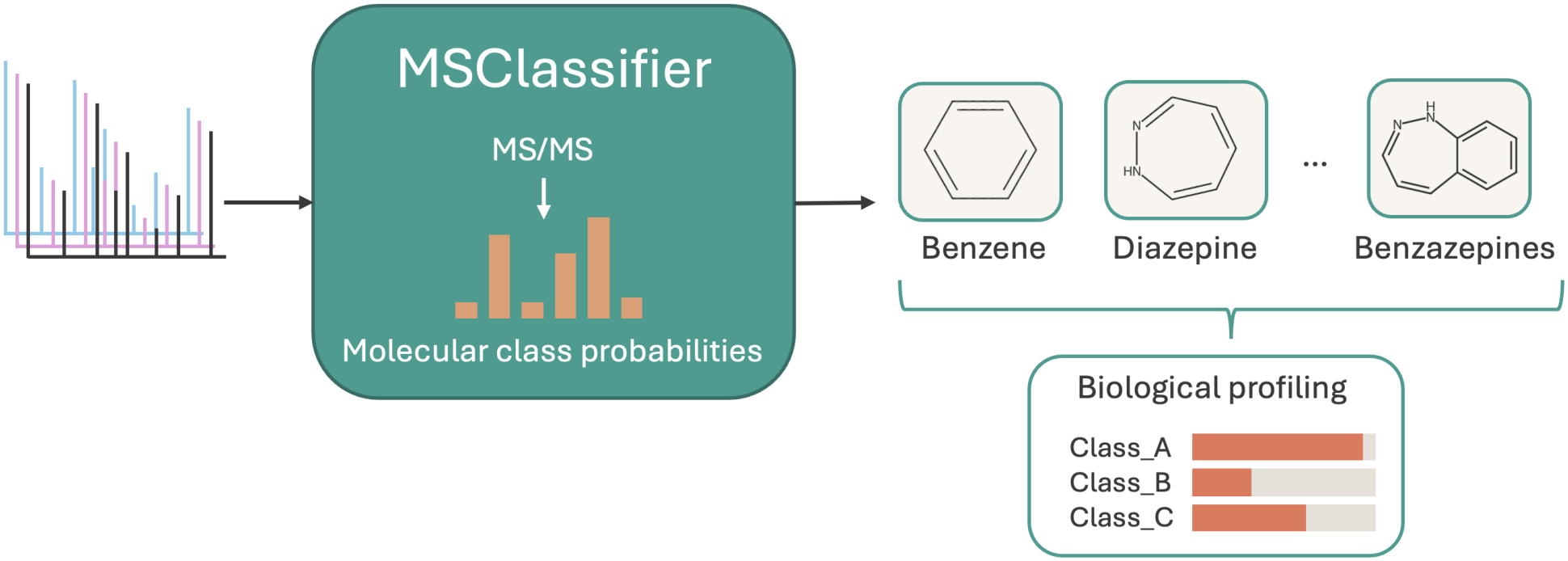

