## Supporting Information for "Chemical Class Prediction from Tandem Mass Spectra through Hierarchical, Large-Scale Molecular Pretraining"

E-mail: soha.hassoun@tufts.edu


#### S1 Supplementary Methods

##### S1.1 MSClassifier Architecture

MSClassifier and its components are depicted in Figure S1. The fingerprint-to-class classification head is based on the feedforward variant of the Hierarchical Multi-label Classification Network (HMCN-F) introduced by Wehrmann et al.[S1] and adapted for enzyme promiscuity prediction by Visani et al.[S2]. A three-layer global trunk maps the 4096-bit fingerprint to a 1024-dimensional hidden representation, and each subsequent trunk layer concatenates the preceding hidden representation with the input fingerprint. A local branch attached to each trunk layer passes its output through a single hidden layer to produce sigmoid outputs for the corresponding ClassyFire tier (superclass, class, and subclass), and the binary cross-entropy losses of the three tiers are summed during training.

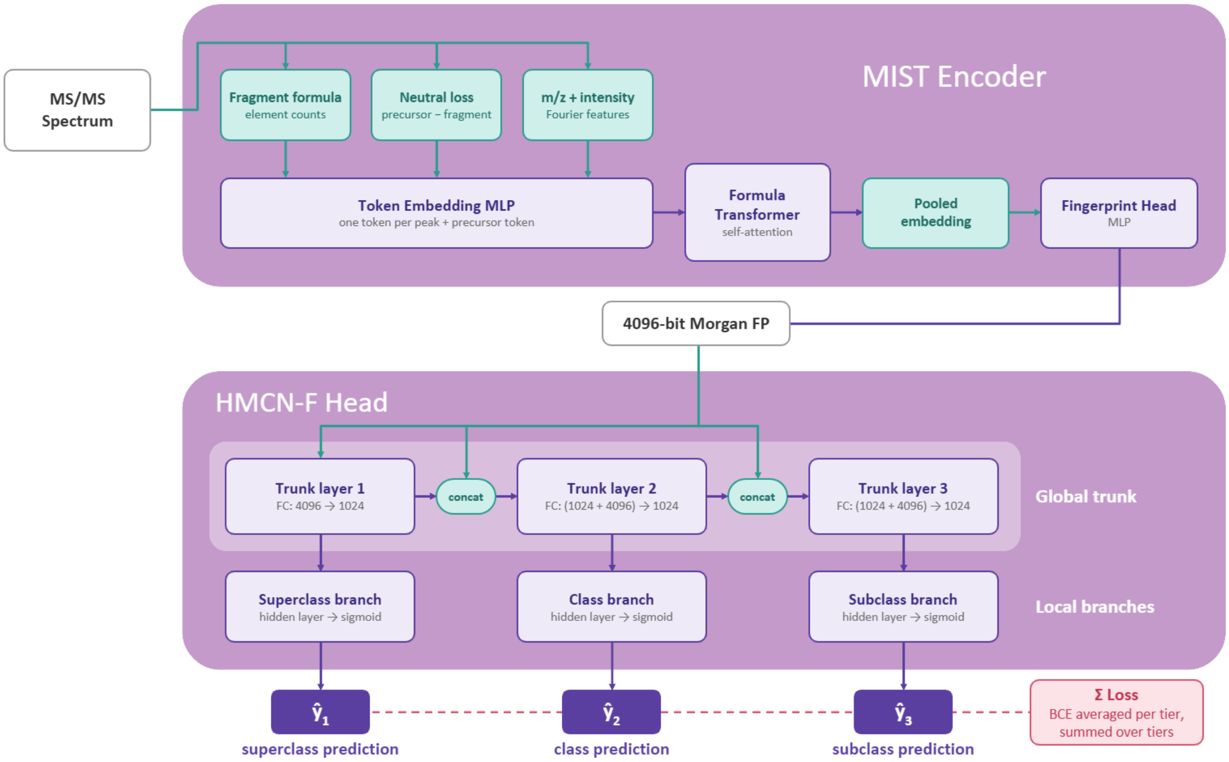


Figure S1: MSClassifier architecture, broken down into its key elements. Teal components represent a discrete computational transformation. Purple elements represent a learned transformation.

#### S1.2 Baseline Architectures

We introduce several baselines of varying architectures to compare against MSClassifier (Figure S2).

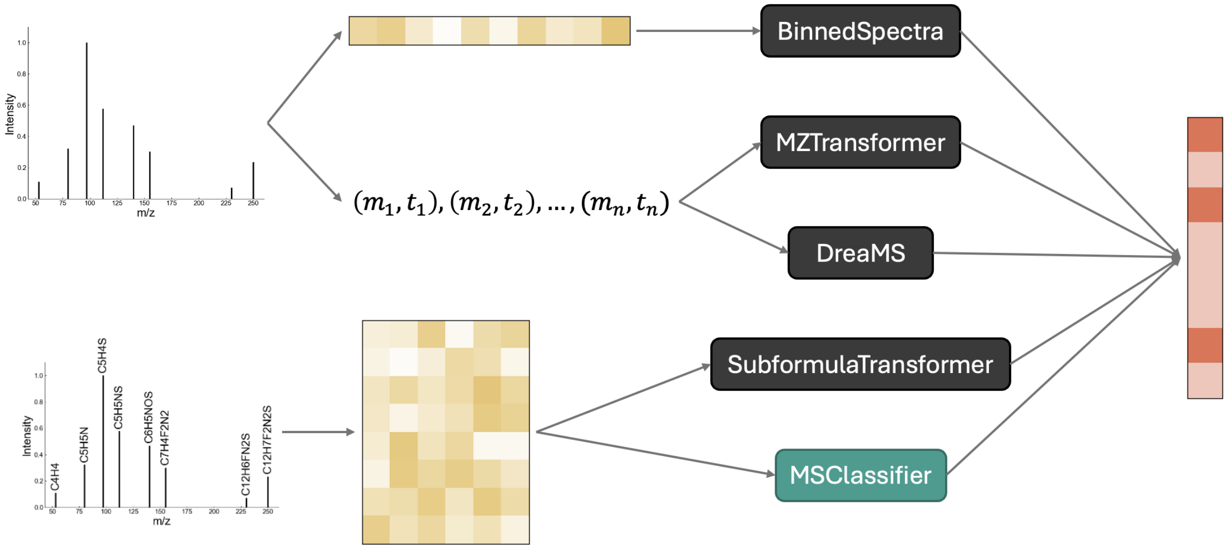


Figure S2: Baseline architectures in comparison to MSClassifier. *BinnedSpectra*, *MZTransformer*, *DreaMS* accept a spectrum containing m/z and intensity values as input. *BinnedSpectra* bins a spectrum into a vector whereas *MZTransformer* and *DreaMS* tokenize peaks. *SubformulaTransformer* and *MSClassifier* take a spectrum with subformula-annotated peaks as input. Each token is a vector representing the elemental composition of the peak subformulas.

### S2 Supplementary Results

#### S2.1 CANOPUS-Mol Dataset Construction

CANOPUS-Mol was obtained from the data release accompanying CANOPUS[S3] (https://bio.informatik.uni-jena.de/data/), which lists InChIKeys of PubChem structures with their ClassyFire annotations. The file contains 1,122,281 unique InChIKeys. Each InChIKey was mapped to a PubChem compound identifier and SMILES using the PubChem bulk mapping files (CID-InChI-Key and CID-SMILES). InChIKeys without a PubChem match (95,371) and structures that RDKit could not parse into a valid molecule (53) were excluded, yielding 1,026,857 molecules, for which 4096-bit radius-2 Morgan fingerprints were computed with RDKit[S4]. Compounds sharing a structure with a MassSpecGym test compound (1,138) were then removed, and the remaining 1,025,719 molecules were split into training (974,433) and validation (51,286) sets.

#### S2.2 Pretraining vs Pretraining followed by fine-tuning

We investigated whether fine-tuning the classification head pretrained on CANOPUS-Mol using MassSpecGym molecular fingerprints further improves chemical class prediction. During fine-tuning, we used computed Morgan fingerprints of molecules in the MassSpecGym training set, retaining duplicates when a molecule was represented by multiple spectra. We used the Adam optimizer with a learning rate of $1 \times 10^{-4}$, a batch size of 256, and a maximum of 20 training epochs.

As shown in Table S1, fine-tuning improves $\text{AP}_{\text{spec}}$ and Precision@k but reduces $\text{AP}_{\text{class}}$. Given our emphasis on classification performance across chemical classes, we selected the classification head pretrained on CANOPUS-Mol without subsequent fine-tuning.

Table S1: Effect of fine-tuning the classification head pretrained on CANOPUS-Mol using MassSpecGym molecular fingerprints. Performance is evaluated on the MassSpecGym test set. Values are point estimates with 95% percentile bootstrap confidence intervals (1,000 resamples) in parentheses.

| Training strategy | $\text{AP}_{\text{spec}}$ | $\text{AP}_{\text{class}}$ | Precision@k |
| --- | --- | --- | --- |
| CANOPUS-Mol | 0.859 (0.856–0.861) | **0.468** (0.455–0.481) | 0.813 (0.811–0.816) |
| CANOPUS-Mol → MassSpecGym | **0.869** (0.866–0.871) | 0.455 (0.445–0.470) | **0.819** (0.816–0.821) |

#### S2.3 Evaluating Hierarchical Classification Methods

We challenge the results achieved with MSClassifier by comparing the results to architectures with varied classification heads which leverage the ClassyFire hierarchy. The first method evaluated is a Coherent Hierarchical Multi-label Classification Neural Network (C-HMCNN)[S5], a neural network with a constraint layer applied to the output of a base MLP network. The Max Constraint Module (MCM) layer imposes that child node probability must be less than parent node probability across the hierarchy. For a parent node $A$ with $n$ child nodes $B_1, B_2, \ldots, B_n$:

$$\text{MCM}_A = \max(h_A, h_{B_1}, h_{B_2}, \ldots, h_{B_n}) \tag{1}$$

where $h$ denotes the raw logit output for each node.

We also develop a GAT classification head inspired by the HMCN-F structure from MSClassifier. The ClassyFire ontology is represented as a directed graph in which nodes correspond to chemical classes across all ClassyFire tiers and edges encode parent-child relationships in the hierarchy. Each node is initialized with a learned embedding computed as the average radius-2 Morgan fingerprint (512 bits) of molecules belonging to that class in the CANOPUS-Mol training set. Nodes with no training examples are initialized with a random embedding. The fingerprint representation is projected and concatenated with each node embedding, providing each node with both spectral and class-specific information.

Message passing is performed using a single graph attention (GAT) convolution layer, operating top-down along the hierarchy. At each node, the representation is updated by aggregating information from neighboring nodes, with attention weights learned independently by each attention head to allow relevant neighbors to contribute more strongly to the aggregation. The outputs of all attention heads are combined to produce the updated node representations, which are passed to a linear output layer to produce class logits. The model is trained using the same hierarchical BCE loss as the HMCN-F classification head.

Both methods are evaluated against MSClassifier under two training protocols: CANOPUS-Mol pretraining only, and pretraining with subsequent fine-tuning on MassSpecGym computed fingerprints (Table S2).

#### S2.4 Class Distribution within MassSpecGym and CANOPUS-Mol

CANOPUS-Mol contains substantially more compounds per class relative to MassSpecGym, especially those that are rare in the MassSpecGym dataset (Figure S3).

Table S2: Class prediction performance on MassSpecGym across hierarchical classification heads. All models use the frozen MIST encoder. HMCN-F head is the classification head used in MSClassifier. “CANOPUS-Mol pretraining only” refers to the classification head pretrained on CANOPUS-Mol without fine-tuning on MassSpecGym spectra. Values are point estimates on the full test set with 95% percentile bootstrap confidence intervals (1,000 resamples) in parentheses. The best result within each training strategy is shown in bold.

| Method | $AP_{spec}$ | $AP_{class}$ | Precision@$k$ |
|---|---|---|---|
| *CANOPUS-Mol pretraining only* | | | |
| HMCN-F head | **0.859** (0.856–0.861) | **0.468** (0.455–0.481) | **0.813** (0.811–0.816) |
| C-HMCNN head | 0.835 (0.832–0.838) | 0.461 (0.448–0.475) | 0.796 (0.793–0.799) |
| GAT head | 0.811 (0.808–0.813) | 0.329 (0.321–0.342) | 0.765 (0.762–0.767) |
| *CANOPUS-Mol pretraining + MassSpecGym fine-tuning* | | | |
| HMCN-F head | **0.869** (0.866–0.871) | **0.455** (0.445–0.470) | **0.819** (0.816–0.821) |
| C-HMCNN head | 0.853 (0.850–0.855) | 0.438 (0.427–0.454) | 0.804 (0.801–0.806) |
| GAT head | 0.818 (0.815–0.821) | 0.326 (0.317–0.338) | 0.765 (0.762–0.768) |

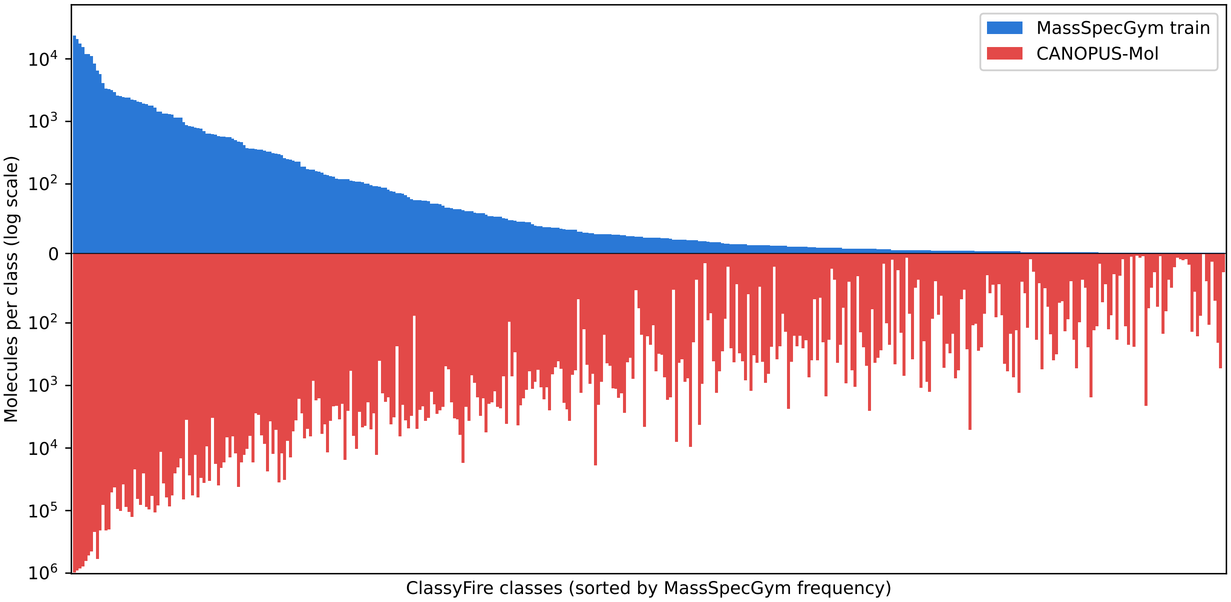


Figure S3: Quantity of molecules with each given class label in the MassSpecGym training dataset and the CANOPUS-Mol dataset (log scale).

#### S2.5 Class-Frequency Stratification

To evaluate model performance as a function of class frequency, we stratified the test-set classes into rare, middle-frequency, and common groups based on the number of test spectra assigned to each class. Classes were ordered from rarest to most common and iteratively accumulated into frequency bins until each bin reached approximately one-third of the total number of test-set label occurrences. A class that brought a bin past this target remained in that bin, and the common bin contained all remaining classes.

This procedure resulted in three frequency groups: the rare group contained 257 classes, with 1–2,618 test spectra per class; the middle-frequency group contained 11 classes, with 2,622–11,037 test spectra per class; and the common group contained 4 classes, with 12,267–16,960 test spectra per class. Thus, the stratification reflects the distribution of test-set examples across classes rather than assigning an equal number of classes to each frequency group. The classes assigned to each group are listed in Table S6.

For each frequency group, $\mathrm{AP}_{\mathrm{class}}$ was computed over the classes assigned to that group, giving equal weight to each class within the group. $\mathrm{AP}_{\mathrm{spec}}$ is computed over all spectra in the test set and therefore reflects aggregate performance weighted by the observed class distribution.

#### S2.6 Per-Class Comparison of Class Assignments

Table S3 reports, overall and within each class-frequency bin, the number of classes for which MSClassifier or the top-ranked MIST candidate achieved higher per-class precision and recall, complementing the means in Table 5.

#### S2.7 Maize Metabolomics Data Processing and Analysis

The maize metabolomics dataset was obtained from Tinte et al.[S6]. Data were acquired on a Waters SYNAPT G1 Q-TOF instrument using data-independent acquisition. The original

Table S3: Number of classes for which MSClassifier or the top-ranked MIST candidate has the higher per-class precision or recall (MSClassifier/top rank, ties in parentheses), overall and within each class-frequency bin, for the comparisons in Table 5. Precision is compared over classes assigned by both methods, and recall over all classes present among the true molecules. Bold marks the method with more classes; ties are not bolded.

| | | By class-frequency bin | | |
|---|---|---|---|---|
| Queries | Overall | Rare | Mid | Common |
| *Classes with higher precision* | | | | |
| All queries | **123**/80 (28) | **120**/68 (28) | 3/**8** (0) | 0/**4** (0) |
| True molecule removed | **150**/45 (31) | **141**/39 (31) | **6**/5 (0) | **3**/1 (0) |
| *Classes with higher recall* | | | | |
| All queries | 30/**177** (65) | 25/**167** (65) | 5/**6** (0) | 0/**4** (0) |
| True molecule removed | **101**/91 (80) | **95**/83 (79) | **6**/4 (1) | 0/**4** (0) |

study analyzed the data using feature-based molecular networking in GNPS[S7] and manual database searching.

For evaluation against previously annotated compounds, we used the positive-mode annotations of Tinte et al.: GNPS spectral library matches (Table S1 of Tinte et al.; 68), which are linked to spectral features through their GNPS feature identifiers, and manually annotated compounds (Table S2 of Tinte et al.; 9), which were matched to spectral features using precursor $m/z$ within $\pm 10$ ppm and retention time within $\pm 0.3$ min. One library match (ziprasidone) was excluded as a false positive. Two manually annotated compounds had no matching feature, and one matched two features, yielding 75 annotation–feature pairs, corresponding to 72 unique structures. Annotated compounds were mapped to InChIKeys through the PubChem REST API[S8] and assigned ClassyFire classes from the CANOPUS-Mol dataset, or from the MassSpecGym ClassyFire annotations for compounds absent from CANOPUS-Mol; a small number of compounds were assigned manually. After class assignment, 67 annotations, corresponding to 64 spectral features, were retained as ground-truth examples for evaluating MSClassifier predictions.

For spectra without an available metabolite annotation, molecular formulas were predicted using BUDDY[S9]. Of the 4,576 positive-mode features remaining after excluding the

72 features with the original study's annotations, BUDDY assigned formulas to 4,262 features (93.1%), of which 4,199 were retained after subformula assignment. Together with the previously annotated features, this resulted in 4,271 spectra with formula annotations. For each formula-annotated spectrum, peaks were prepared by the same process as MIST's training data (peaks above the precursor $m/z$ were removed, intensities were normalized to the base peak and square-root transformed, and the 60 most intense peaks retained), and plausible subformulae were exhaustively generated and matched to these peaks within $\pm 20$ ppm. MSClassifier was subsequently applied to these spectra to obtain chemical class predictions. Predicted class sets were obtained by thresholding the class probabilities at $\tau_{\text{MSClassifier}} = 0.497$, the threshold selected on the benchmark's validation set.

For the treatment-level analysis, class abundances were calculated from the intensities of features assigned to each chemical class. Because the original study reported increased abundance of most molecular families under biostimulant treatment, each class's mean feature intensity was normalized by the mean intensity of all 4,271 analyzed features in the same injection sample to capture class-specific changes beyond this general increase. For each chemical class, the $\log_2$ fold-change in normalized mean feature intensity was calculated relative to the control-drought group. Comparisons included soil and foliar biostimulant application under drought conditions, as well as foliar application under normal and drought conditions. Classes were included in the analysis based on MSClassifier predictions, without additional filtering based on individual metabolite identification.

For statistical comparisons, the design comprises six groups (control, soil-applied, and foliar-applied biostimulant, each under well-watered and drought conditions), each with five biological replicates (pots) harvested 1, 3, 7, and 14 days after treatment and analyzed in technical triplicate (357 LC-MS injections after excluding quality-control samples; one well-watered soil-treated replicate lacks one harvest day). For each class, the mean intensity of its predicted features in each injection, with undetected features counted as zero, was averaged over technical replicates within each biological replicate and harvest day and then over separate harvest days, giving one value per biological replicate. Groups were compared on these values, without normalization, using two-sided exact Mann-Whitney U tests ($n = 5$ per group): control-drought versus control-well-watered, soil-drought and foliar-drought versus control-drought, and foliar-drought versus soil-drought. Where noted in the main text, the same test was applied to the per-replicate values after normalizing each class's mean intensity by the mean intensity of all analyzed features in the same injection.

#### S2.8 Maize metabolomics Case Study

To assess the performance of MSClassifier on an independent metabolomics dataset, we evaluated its chemical class predictions against the ClassyFire classes of previously annotated compounds. Table S4 summarizes prediction performance across the 64 spectral features retained for evaluation (Section S2.7).

To complement the treatment-associated chemical class patterns reported in the main manuscript, Table S5 reports the normalized $\log_2$ fold-changes in mean feature intensity relative to the control-drought group for the 25 most frequently predicted chemical classes and selected classes of biological interest.

Table S4: MSClassifier performance on data from Tinte et al., treating author annotations as ground truth, with per-class AP for classes with at least 10 positive examples in the dataset.

| **Class** | **AP** | $n_{positive}$ |
|---|---|---|
| Organooxygen compounds | 0.990 | 58 |
| Organic oxides | 0.999 | 55 |
| Carboxylic acids and derivatives | 0.974 | 40 |
| Phenols | 0.972 | 38 |
| Benzene and substituted derivatives | 0.979 | 38 |
| Fatty acyls | 0.927 | 24 |
| Cinnamic acids and derivatives | 0.927 | 23 |
| Heteroaromatic compounds | 0.800 | 20 |
| Oxacyclic compounds | 0.868 | 17 |
| Organonitrogen compounds | 0.959 | 16 |
| Pyrans | 0.763 | 14 |
| Benzopyrans | 0.916 | 14 |
| Hydroxy acids and derivatives | 0.953 | 11 |
| Flavonoids | 0.962 | 10 |
| Vinylogous acids | 0.981 | 10 |

Table S5: Normalized $\log_2$ fold-change in mean feature intensity relative to control-drought plants for the 25 most frequently predicted classes and selected classes of biological interest.

| Class | $n$ | C/N | S/N | S/D | F/N | F/D |
|---|---|---|---|---|---|---|
| *Top 25 classes by feature count* | | | | | | |
| Organooxygen compounds | 3799 | 0.00 | 0.00 | 0.00 | −0.00 | −0.00 |
| Organic oxides | 3496 | 0.00 | −0.00 | −0.00 | −0.01 | −0.00 |
| Carboxylic acids and derivatives | 2336 | 0.02 | 0.01 | −0.00 | 0.01 | 0.03 |
| Organonitrogen compounds | 2307 | 0.04 | 0.00 | −0.01 | 0.02 | 0.03 |
| Oxacyclic compounds | 2245 | −0.04 | −0.01 | −0.00 | −0.03 | −0.03 |
| Azacyclic compounds | 1514 | 0.02 | 0.01 | −0.01 | 0.02 | 0.03 |
| Heteroaromatic compounds | 1440 | −0.03 | −0.02 | −0.01 | −0.07 | −0.07 |
| Benzene and substituted derivatives | 1366 | −0.05 | −0.00 | 0.01 | −0.05 | −0.03 |
| Oxanes | 933 | −0.04 | 0.01 | 0.02 | 0.02 | 0.03 |
| Fatty Acyls | 756 | 0.06 | 0.02 | −0.03 | 0.04 | 0.13 |
| Benzopyrans | 746 | −0.05 | −0.03 | −0.01 | −0.10 | −0.09 |
| Phenols | 745 | −0.07 | −0.03 | 0.00 | −0.10 | −0.09 |
| Pyrans | 726 | −0.05 | −0.03 | −0.00 | −0.10 | −0.11 |
| Phenol ethers | 683 | −0.06 | 0.05 | 0.05 | −0.04 | 0.01 |
| Vinylogous acids | 470 | −0.05 | −0.01 | 0.01 | −0.08 | −0.08 |
| Azoles | 344 | −0.01 | 0.02 | −0.04 | 0.03 | 0.05 |
| Pyridines and derivatives | 329 | −0.02 | 0.05 | 0.02 | −0.02 | 0.06 |
| Naphthalenes | 308 | −0.08 | 0.02 | 0.06 | 0.06 | 0.01 |
| Lactones | 302 | −0.06 | −0.00 | 0.02 | −0.01 | −0.09 |
| Prenol lipids | 285 | −0.00 | 0.01 | −0.05 | 0.10 | 0.10 |
| Propargyl-type 1,3-dipolar organic compounds | 264 | 0.00 | −0.00 | 0.00 | 0.03 | 0.04 |
| Flavonoids | 238 | −0.04 | −0.02 | 0.00 | −0.12 | −0.12 |
| Lactams | 235 | −0.08 | −0.05 | −0.02 | 0.00 | 0.05 |
| Sulfonyls | 205 | −0.01 | −0.07 | −0.08 | −0.09 | −0.12 |
| Diazines | 203 | 0.07 | 0.01 | −0.01 | −0.02 | −0.04 |
| *Classes of biological interest* | | | | | | |
| Glycerophospholipids | 25 | −0.07 | −0.01 | 0.15 | 0.29 | 0.41 |

Class intensities are normalized by the mean intensity of all features in each sample ($n = 4{,}271$ spectra; classes assigned at the validation-selected threshold of 0.497). C/N = Control/Normal; S/N = Soil/Normal; S/D = Soil/Drought; F/N = Foliar/Normal; F/D = Foliar/Drought.

### S3 Supplementary Data

Table S6: ClassyFire classes grouped into rare, middle-frequency, and common categories based on their frequency in the MassSpecGym test set. Each group accounts for approximately one-third of all test-set label occurrences. For each chemical class, we report the number of test spectra annotated with that class. The stratification procedure is described in Section S2.5.

| Class | Test spectra |
| --- | ---: |
| *Common (4 classes, 57,825 label occurrences)* | |
| Organooxygen compounds | 16,960 |
| Organic oxides | 14,999 |
| Organonitrogen compounds | 13,599 |
| Carboxylic acids and derivatives | 12,267 |
| *Middle-frequency (11 classes, 62,535 label occurrences)* | |
| Azacyclic compounds | 11,037 |
| Benzene and substituted derivatives | 10,177 |
| Heteroaromatic compounds | 8,709 |
| Oxacyclic compounds | 6,952 |
| Phenol ethers | 4,740 |
| Fatty Acyls | 4,249 |
| Azoles | 4,101 |
| Prenol lipids | 3,451 |
| Oxanes | 3,434 |
| Diazines | 3,063 |
| Pyridines and derivatives | 2,622 |
| *Rare (257 classes, 63,185 label occurrences)* | |
| Aryl halides | 2,618 |
| Piperidines | 2,486 |
| Propargyl-type 1,3-dipolar organic compounds | 2,335 |
| Phenols | 2,262 |
| Lactams | 2,262 |
| Organofluorides | 1,981 |
| Sulfenyl compounds | 1,787 |
| Organochlorides | 1,707 |
| Vinylogous amides | 1,543 |
| Imidolactams | 1,529 |
| Thioethers | 1,509 |
| Sulfonyls | 1,497 |
| Pyrroles | 1,402 |
| Vinylogous acids | 1,369 |
| Lactones | 1,360 |

*(continued)*

| Class | Test spectra |
|---|---:|
| Steroids and steroid derivatives | 1,357 |
| Organic carbonic acids and derivatives | 1,209 |
| Diazinanes | 1,147 |
| Organic sulfonic acids and derivatives | 1,147 |
| Azepanes | 1,085 |
| Tropones | 1,050 |
| Indoles and derivatives | 1,043 |
| Naphthalenes | 1,038 |
| Quinolidines | 1,030 |
| Benzopyrans | 971 |
| Alkyl halides | 963 |
| Vinyl halides | 956 |
| Pyrrolidines | 922 |
| Pyrans | 882 |
| Haloalkenes | 778 |
| Carboximidic acids and derivatives | 732 |
| Macrolides and analogues | 695 |
| Thiophenes | 690 |
| Tetrahydrofurans | 647 |
| Furans | 611 |
| Vinylogous esters | 583 |
| Cinnamic acids and derivatives | 568 |
| Diazanaphthalenes | 538 |
| Quinolines and derivatives | 521 |
| Azolines | 493 |
| Flavonoids | 467 |
| Oxepanes | 415 |
| Organobromides | 387 |
| Benzimidazoles | 384 |
| Tetracyclines | 358 |
| Macrolactams | 326 |
| Oxazinanes | 299 |
| Tetrahydroisoquinolines | 277 |
| Imidazopyrimidines | 261 |
| Anthracenes | 255 |
| Oxolanes | 250 |
| Coumarans | 249 |
| Epoxides | 240 |
| Azolidines | 228 |
| Pyrazolopyrimidines | 227 |
| Benzofurans | 223 |
| Triazines | 221 |

*(continued)*

| Class | Test spectra |
| --- | ---: |
| Hydroxy acids and derivatives | 212 |
| Pyridopyrimidines | 211 |
| Benzodioxoles | 210 |
| Allyl-type 1,3-dipolar organic compounds | 204 |
| Organic oxoazanium compounds | 192 |
| Peptidomimetics | 188 |
| Azetidines | 185 |
| Benzothiazoles | 175 |
| Organic phosphoric acids and derivatives | 173 |
| Vinylogous thioesters | 173 |
| Dioxins | 171 |
| Naphthopyrans | 168 |
| Benzodioxanes | 164 |
| Thioacetals | 153 |
| Isoindoles and derivatives | 151 |
| Phenylpropanoic acids | 138 |
| Pyrrolines | 133 |
| Thiophenol ethers | 129 |
| Isothioureas | 128 |
| Isoquinolines and derivatives | 125 |
| Tetralins | 122 |
| Triazolopyrazines | 119 |
| Thienopyrimidines | 117 |
| Coumarins and derivatives | 115 |
| Pyrrolopyridines | 108 |
| Isoflavonoids | 100 |
| Dioxolanes | 98 |
| Azepines | 97 |
| Imidazopyridines | 95 |
| Pyrrolopyrimidines | 95 |
| Thioureas | 92 |
| Phenol esters | 92 |
| Macrolide lactams | 91 |
| Azaphilones | 91 |
| Imidothioesters | 90 |
| Flavonolignans | 90 |
| Phenanthrenes and derivatives | 86 |
| Organoiodides | 85 |
| Tannins | 78 |
| Imidothioic acids and derivatives | 77 |
| Quinolizidines | 76 |
| Benzazepines | 76 |

*(continued)*

| Class | Test spectra |
|---|---:|
| Harmala alkaloids | 76 |
| Benzopyrazoles | 75 |
| Azobenzenes | 70 |
| Isocoumarans | 70 |
| Quinolizines | 69 |
| Organic sulfuric acids and derivatives | 69 |
| Furopyrans | 63 |
| Stilbenes | 61 |
| Dioxanes | 61 |
| Thienopyridines | 60 |
| Organic oxoanionic compounds | 60 |
| Sulfoxides | 60 |
| Pteridines and derivatives | 58 |
| Dihydrofurans | 58 |
| Lupin alkaloids | 57 |
| Triazolopyrimidines | 50 |
| Organic thiophosphoric acids and derivatives | 49 |
| Indanes | 48 |
| Thiolanes | 48 |
| Saccharolipids | 48 |
| Benzodiazepines | 47 |
| Orthocarboxylic acid derivatives | 47 |
| Benzoxazines | 47 |
| Purine nucleotides | 45 |
| Thiazinanes | 45 |
| Benzoxazoles | 43 |
| Organic phosphonic acids and derivatives | 43 |
| Thiohemiaminal derivatives | 43 |
| Furofurans | 43 |
| Organic disulfides | 43 |
| Azaspirodecane derivatives | 42 |
| Thianes | 42 |
| Sulfinyl compounds | 42 |
| Triazolopyridines | 41 |
| Pyrrolotriazines | 41 |
| Linear 1,3-diarylpropanoids | 41 |
| Thiols | 39 |
| Dioxoles | 37 |
| Pyridine nucleotides | 36 |
| Imidazo[1,2-a]pyridines | 36 |
| Cytochalasans | 33 |
| Perylenequinones | 33 |

*(continued)*

| Class | Test spectra |
| --- | ---: |
| 2-arylbenzofuran flavonoids | 33 |
| Organothiophosphorus compounds | 32 |
| Trioxanes | 32 |
| Oxetanes | 30 |
| Pyrazolopyridines | 30 |
| Benzothiophenes | 30 |
| Pyrrolopyrazoles | 30 |
| Thiazines | 29 |
| Purine nucleosides | 29 |
| Thiocarbonyl compounds | 29 |
| Keto acids and derivatives | 28 |
| Diazepanes | 28 |
| Dihydrothiophenes | 27 |
| Pyridopyrazines | 27 |
| Tropane alkaloids | 23 |
| Dioxepanes | 23 |
| Halohydrins | 22 |
| Benzothiopyrans | 22 |
| Unsaturated hydrocarbons | 22 |
| Thiocarboxylic acids and derivatives | 21 |
| (5'->5')-dinucleotides | 21 |
| Glycerolipids | 20 |
| Tetrapyrroles and derivatives | 20 |
| Polypeptides | 20 |
| Fluorenes | 18 |
| Diazepines | 18 |
| Triazolopyridazines | 18 |
| Carbothioic S-esters | 18 |
| Haloacetylenes and derivatives | 18 |
| Morphinans | 16 |
| Oxazepines | 14 |
| Thiopyrans | 14 |
| Pyranopyridines | 14 |
| Indolizidines | 13 |
| Benzothiazines | 13 |
| Benzoxazepines | 13 |
| Thiadiazines | 12 |
| Angucyclines | 12 |
| Quinuclidines | 11 |
| Pyrimidine nucleosides | 11 |
| Thienopyrans | 11 |
| Furopyridines | 11 |

*(continued)*

| Class | Test spectra |
| --- | ---: |
| Benzotriazoles | 10 |
| Pyrimidodiazepines | 10 |
| Depsides and depsidones | 10 |
| Dithioles | 10 |
| Dithiolanes | 9 |
| Naphthofurans | 9 |
| Triazolothiazoles | 9 |
| Triazinanes | 9 |
| Neoflavonoids | 8 |
| Strychnos alkaloids | 8 |
| Organic dithiophosphoric acids and derivatives | 8 |
| Imidazopyrazines | 8 |
| Benzoxathioles | 7 |
| Oxazolopyridines | 7 |
| Thiochromanes | 7 |
| Carbides | 7 |
| Naphthacenes | 6 |
| Diazaspirononane derivatives | 6 |
| Benzothiazepines | 6 |
| Thienopyrroles | 6 |
| Isocoumarins and derivatives | 6 |
| Pyrazolotriazines | 6 |
| Pyranopyrimidines | 6 |
| Pyridodiazepines | 6 |
| Thiadiazinanes | 6 |
| Isobenzofurans | 6 |
| Pyrazolo[3,4-b]pyrazines | 6 |
| Indenes and isoindenes | 5 |
| Thietanes | 5 |
| 3,4-dihydrocoumarins | 5 |
| Pyrrolopyrazines | 4 |
| Corynanthean-type alkaloids | 4 |
| Indolonaphthyridine alkaloids | 4 |
| Imidazo[1,2-a]pyrimidines | 4 |
| Imidazo[1,5-a]pyrazines | 4 |
| Dibenzocycloheptenes | 3 |
| Thiolactams | 3 |
| Pyrrolizines | 3 |
| Benzothiepins | 3 |
| Organic nitric acids and derivatives | 3 |
| Thioamides | 3 |
| Lignan glycosides | 3 |

*(continued)*

| Class | Test spectra |
| --- | ---: |
| Isochromanequinones | 3 |
| Furopyrroles | 3 |
| Dioxolopyrans | 3 |
| Pyrroloazepines | 3 |
| Pyranodioxins | 3 |
| Anthracyclines | 3 |
| Piperazinopiperidines | 3 |
| Isothiochromenes | 3 |
| Thiochromenes | 3 |
| Imidazopiperidines | 3 |
| Ergoline and derivatives | 3 |
| Imidoyl halides | 3 |
| Dihydroisoquinolines | 3 |
| Thienopyridazines | 3 |
| Carbothioic S-lactones | 3 |
| Dithiocarbamic acids and derivatives | 3 |
| Pyrazolo[1,5-a][1,3,5]triazines | 3 |
| Pyrazolo[1,5-d][1,2,4]triazines | 3 |
| 1,3-thiazolo[5,4-d]pyrimidines | 3 |
| Furo[2,3-d]pyrimidines | 3 |
| Benzo-1,2,3-triazines | 3 |
| Organic phosphines and derivatives | 2 |
| Organometalloid compounds | 2 |
| Lignan lactones | 2 |
| Aspidospermatan-type alkaloids | 2 |
| Aryltetralin lignans | 2 |
| Organic metal salts | 2 |
| Allyl sulfur compounds | 2 |
| Oxadiazines | 2 |
| Thienoimidazoles | 1 |
| Thienothiazoles | 1 |
| Phenalenes | 1 |

(S5) Giunchiglia, E.; Lukasiewicz, T. Coherent Hierarchical Multi-Label Classification Networks. Advances in Neural Information Processing Systems. 2020.

(S6) Tinte, M. M.; Masike, K.; Steenkamp, P. A.; Huyser, J.; van der Hooft, J. J. J.; Tugizimana, F. Computational Metabolomics Tools Reveal Metabolic Reconfigurations Underlying the Effects of Biostimulant Seaweed Extracts on Maize Plants under Drought Stress Conditions. *Metabolites* **2022**, *12*, 487.

(S7) Aron, A. T.; Gentry, E. C.; McPhail, K. L.; Nothias, L.-F.; Nothias-Esposito, M.; Bouslimani, A.; Petras, D.; Gauglitz, J. M.; Sikora, N.; Vargas, F.; others Reproducible molecular networking of untargeted mass spectrometry data using GNPS. *Nature protocols* **2020**, *15*, 1954–1991.

(S8) Kim, S.; Chen, J.; Cheng, T.; Gindulyte, A.; He, J.; He, S.; Li, Q.; Shoemaker, B. A.;

Thiessen, P. A.; Yu, B.; others PubChem 2025 update. *Nucleic acids research* **2025**, *53*, D1516–D1525.

(S9) Xing, S.; Shen, S.; Xu, B.; Li, X.; Huan, T. BUDDY: molecular formula discovery via bottom-up MS/MS interrogation. *Nature Methods* **2023**, *20*, 881–890.
